# Reduced gene repertoire in the mitochondrial genome of the CRuMs member *Glissandra* sp. TS056

**DOI:** 10.64898/2026.12.23.776522

**Authors:** Ryu Isogai, Akari Hirasawa, Takashi Shiratori, Takuro Nakayama, Yuji Inagaki

## Abstract

Comparative studies of mitochondrial (mt) genomes are valuable for reconstructing the repertoire of proteins encoded in the ancestral mt genome and, thus, for understanding early eukaryotic evolution. Among all mt genomes studied so far, that of *Mantamonas sphyraenae*, a member of the CRuMs clade, is unique in retaining genes encoding all four subunits of the Sec translocon. This unique trait in the *M. sphyraenae* mt genome is significant for inferring the early evolution of mt genomes and eukaryotes. However, besides *M. sphyraenae*, a single mt genome of *Diphylleia rotans* has been reported for CRuMs members, leaving the overall evolution of gene repertoire in CRuMs mt genomes unclear. In this study, we sequenced the mt genome of a novel *Glissandra* strain belonging to CRuMs. The newly sequenced mt genome has a gene repertoire similar to but smaller than that of *D. rotans* and bears unique structural features, including inverted repeats not found in the two CRuMs mt genomes reported prior to this study. This study provides new insights into mt genome diversity within the CRuMs clade.

## Introduction

Mitochondria are organelles that can be traced back to an alphaproteobacterial endosymbiont established in the early evolution of eukaryotes. Because of their bacterial ancestry, they still retain bacterial genomes (Burger et al. 2003; Roger et al. 2017; Butenko et al. 2024). Compared with the genomes of free-living bacteria, mitochondrial (mt) genomes are highly reduced in both size and gene repertoire. For example, the jakobid *Andalucia godoyi*, which has the largest number of genes among the mt genomes reported to date, possesses an mt genome of 67,656 bp encoding 100 genes (Burger et al. 2013), whereas the alphaproteobacterium *Rickettsia prowazekii* has a genome of about 1.1 Mbp encoding over 834 genes (Andersson et al. 1998). Even after mitochondrial endosymbiosis was completed, the reductive process has been worked mt genomes in a lineage-specific manner, shaping a currently observed diversity in both genome size and gene repertoire in mt genomes across eukaryotes. *A. godoyi* mt genome about 67 Kbp encodes, so far, a larger number of proteins than any mt genomes investigated, while the malaria parasite *Plasmodium falciparum* is known to have one of the most reduced mt genomes; the *P. falciparum* mt genome is 6 Kbp in size and encodes only three protein-coding genes (Feagin 1992; Vaidya et al. 1993). Elucidating the evolutionary process that generates such extensive diversity in mt genomes is important for inferring how diversity arises in extant eukaryotes. Thus, comparative studies of the mt genomes across diverse eukaryotes may provide clues for eukaryotic evolution.

A significant advance in mt genome evolution was recently yielded by sequencing the mt genome of the CRuMs member, *Mantamonas sphyraenae* (Moreira et al. 2024). This mt genome encodes 91 genes, a number comparable to those of jakobids, including *A. godoyi*. Notably, it encodes the full set of genes for the Sec translocase components, namely *secA, secY, secE*, and *secG*. To date, it is the only known mt genome that encodes all four *sec* genes. Because gene loss is likely the main driving force that shaped the current diversity of mt gene repertoires, the gene-rich mt genome of *M. sphyraenae* likely retains ancestral features lost in other eukaryotes, making this organism important for early eukaryotic evolution. However, the organismal diversity of CRuMs, initially proposed in 2018 based on phylogenomic analyses (Brown et al. 2018), is currently restricted to mantamonads, diphylleids, rigifilids, and glissandrids, and the complete mt genomes are available only for *M. sphyraenae* and the diphylleid *Diphylleia rotans*. Thus, neither the true organismal diversity of CRuMs nor the diversity of their mt gene repertoire has been sufficiently unveiled.

Unicellular eukaryotes *Glissandra* spp. have been identified in marine environments, but their phylogenetic positions were unsettled in the tree of eukaryotes until recently. Some of us conducted phylogenomic analyses and firmly placed them within the CRuMs clade—*G. oviformis* branched at the base of *Rigifila ramosa* and diphylleids in phylogenomic analyses of 340 proteins (Yazaki et al. 2025). In this study, we report the complete mt genome of a new strain of *Glissandra, Glissandra* sp. TS056. *Glissandra* sp. TS056 mt genome bears unique structural features not found in the mt genomes of other relatives, and its mt gene repertoire appeared to be a subset of that of *D. rotans*, suggesting that a reductive process operated on the ancestral mt genome of glissandrids.

## Materials & Methods

### Establishing culture of strain TS056

A seawater sample was collected from Toyosuna Beach, Japan, on November 10, 2024. A clonal culture of strain TS056 was established by single-cell isolation using a micropipette, following the method described for *Glissandra oviformis* (Yazaki et al. 2025). The isolated cell was incubated with a culture of *Bigelowiella natans* in ESM medium (Kawachi et al. 2013). The resulting two-member culture was maintained at 20 °C under a 14 h light/10 h dark cycle. For light microscopic observations, cells of strain TS056 were observed using a Zeiss Axio Imager A2 microscope (Zeiss) equipped with an Olympus DP73 camera (Olympus).

### Genome and transcriptome analyses

We extracted DNA using the DNeasy Plant Mini Kit (Qiagen Science), according to the product protocol. The DNA library was prepared using the TruSeq Nano DNA (350) kit. We obtained paired-end 151 bp reads by Illumina NovaSeq X Plus at Macrogen, Japan. We extracted RNA using the TRIzol Reagent according to the product’s protocol. The cDNA library was prepared with the SMART-Seq v4 Ultra Low Input RNA kit and Nextera XT DNA Library Preparation kit, and sequenced as paired-end 101 bp reads by Illumina NovaSeq X Plus at Macrogen, Japan. The DNA-seq and RNA-seq reads were deposited in the Sequence Read Archive database under accession numbers DRR1300845 and DRR1300846, respectively.

The DNA and RNA-seq reads were processed using fastp v.1.0.1 (Chen 2025) with default settings for quality control. To avoid contamination of *B. natans* fed to strain TS056, we performed DNA and RNA mapping against the nuclear, mitochondrial, plastid, and nucleomorph genomes of *B. natans* (NCBI accession numbers, GCA_000320545.1, HQ840955.1, NC_008408.1, and NC_010006.1) by BWA-MEM v.0.7.19 (Li 2013) or HISAT2 v.2.2.1 (Kim et al. 2019) with default settings. We then retrieved unmapped reads to employ the analyses described below.

### Phylogenetic analysis of nuclear small subunit ribosomal RNA genes

We recovered the nuclear small subunit ribosomal RNA gene (nucSSU rDNA) sequence from the whole-genome assembly of strain TS056. We ran BLASTN v.2.16.0 (Camacho et al. 2009) against all contigs generated from the DNA-seq reads (see below for details of the first step assembly) using the *G. oviformis* nucSSU rDNA sequence (GenBank accession no. LC868286.1) as a query. We retrieved a 5,561 bp-long contig of nucSSU rDNA with multiple introns. This contig was identified as part of the SSU rDNA region by cmscan program in Infernal v.1.1.5 (Nawrocki and Eddy 2013) with covariance models from the Rfam v.15.0 database (Ontiveros-Palacios et al. 2025). To determine intron-exon boundaries, we mapped RNA-seq reads to this contig by HISAT2 with default settings. We calculated read depth by samtools v. 1.17 (Danecek et al. 2021) based on the mapped reads that were uniquely mapped (NH:i:1) and properly paired (SAM flag 0x2) primary alignments (see Appendix 1). We extracted the nucSSU rDNA exon sequence and added it to the nucSSU rDNA alignment analyzed in Yazaki et al. (2025). The nucSSU rDNA sequences from phylogenetically broad eukaryotes, including the two *Glissandra* spp., were realigned using MAFFT v.7.526 (Katoh and Standley 2013) with the L-INS-i strategy. Subsequently, we trimmed ambiguously aligned positions using BMGE v.2.0 (Criscuolo and Gribaldo 2010) with default settings, leaving 1,623 nucleotide positions for the phylogenetic analyses described below. We provided the strain TS056 nucSSU rDNA sequence and the final nucSSU rDNA alignment as supplementary data. The maximum likelihood (ML) tree was inferred by IQ-TREE v.3.1.4 (Wong et al. 2026). Statistical support values for bipartitions in the ML tree were calculated by ultrafast bootstrap approximation (UFBoot2) (Hoang et al. 2018), SH-aLRT (Guindon et al. 2010), and non-parametric bootstrap (BP) analyses (Felsenstein 1985) with 2,000, 2,000, and 100 iterations, respectively. We applied the GTR+R9 model, selected as the best evolutionary model by ModelFinder (Kalyaanamoorthy et al. 2017) implemented in IQ-TREE, to the analyses described above.

### Mitochondrial genome assembly and annotation

We conducted a two-step assembly to reconstruct the mt genome of strain TS056. First, we performed whole-genome assembly with Unicycler v.0.5.1 (Wick et al. 2017) with default settings. We assumed that the large contigs likely derived from the *Glissandra* nuclear genome or putative genomes of bacteria in the culture medium. Thus, we discarded the DNA-seq reads mapped to contigs larger than 100 Kbp. After the first step, we expected the reads derived from the mt genome to be concentrated in the remaining reads. We then assembled the filtered reads using SPAdes v.4.2.0 (Prjibelski et al. 2020) in isolate mode with multi-k-mer settings (27, 53, 71, 87, 99, 111, 119, and 127). From the contigs obtained in the second step, we reconstructed the circular mt genome consisting of three contigs—one corresponding to inverted repeats and two single-copy regions bridging inverted repeats. The nucleotide sequence of the circularized mt genome was submitted to GenBank and are waiting for the formal GenBank/EMBL/DDBJ accession number. The submitted GenBank file available as a part of supplementary data.

We annotated the mt genome with MFannot (https://megasun.bch.umontreal.ca/apps/mfannot/) (Lang et al. 2023) using genetic code table 1. As MFannot failed to predict functions of some open reading frames (ORFs), we explored their putative functions using Phyre2.2 (Powell et al. 2025), AlphaFold3 (Abramson et al. 2024) coupled with Foldseek (van Kempen et al. 2024) and HHpred (Zimmermann et al. 2018; Gabler et al. 2020). For rRNA genes, we used the cmscan program in Infernal v.1.1.5 (Nawrocki and Eddy 2013) with covariance models from the Rfam v.15.0 database (Ontiveros-Palacios et al. 2025). We scrutinized the intron identified in the SSU rRNA gene by mapping RNA-seq reads to the mt genome using HISAT2 v2.2.1. Palindromic repeats in the mt genome were searched for using EMBOSS Explorer (https://emboss.bioinformatics.nl/cgi-bin/emboss/palindrome ) with the settings described in Kamikawa et al. (2016). Finally, we visualized the genome map using the OGDraw server (Greiner et al. 2019).

**Table 1.**
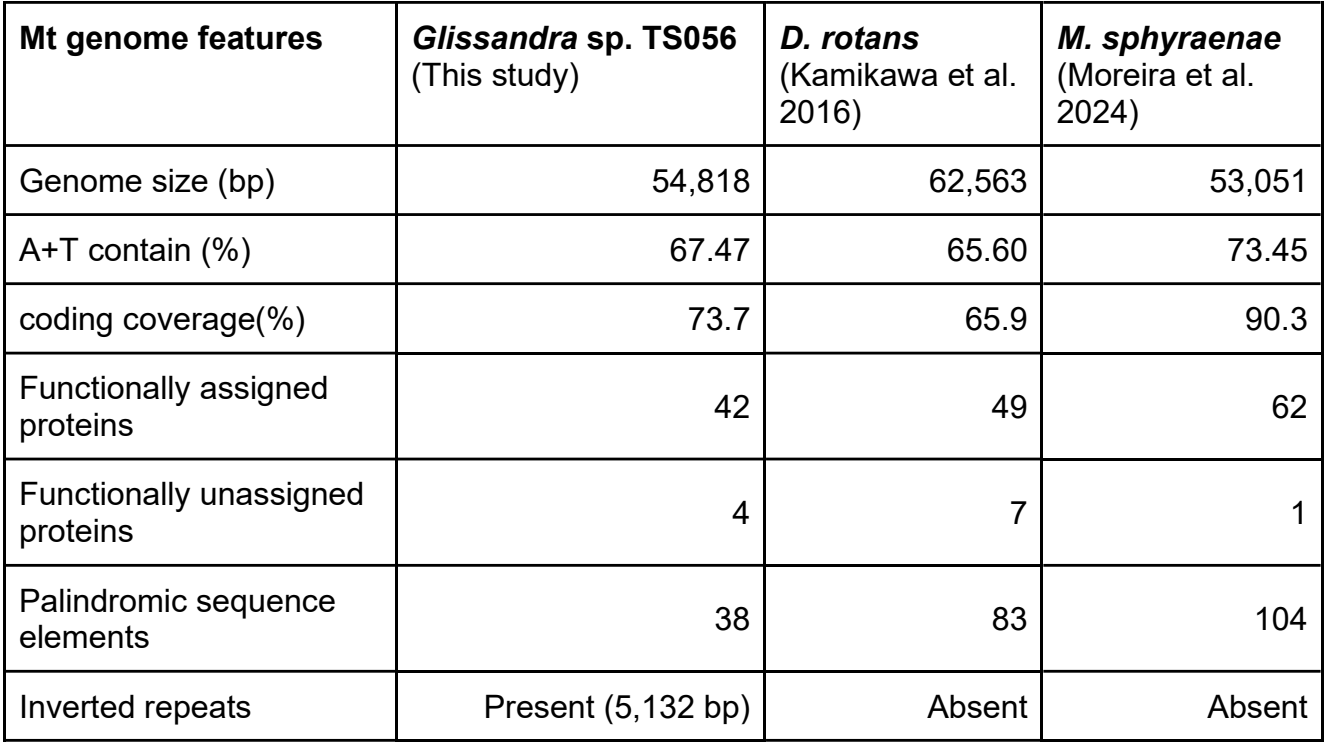
Comparison of the mt genome of three members of CRuMs, *Glissandra* sp. TS056, *D. rotans*, and *M. sphyrasenae*.

## Resutls

### Strain TS056 as a new species of the genus *Glissandra*

Light microscopic observations showed that cells of strain TS056 were oval to ovoid and approximately 5 μm in size (Figures 1A-C). Cells glided on the substrate and possessed anteriorly and posteriorly directed flagella. Most of the length of both flagella remained in contact with the substrate, and only the tip of the anterior flagellum moved back and forth. These morphological and behavioral characteristics are consistent with those of the genus *Glissandra* and resemble those of *G. oviformis* and *G. innuerende* (Patterson and Simpson 1996; Yazaki et al. 2025).

**Figure 1.**
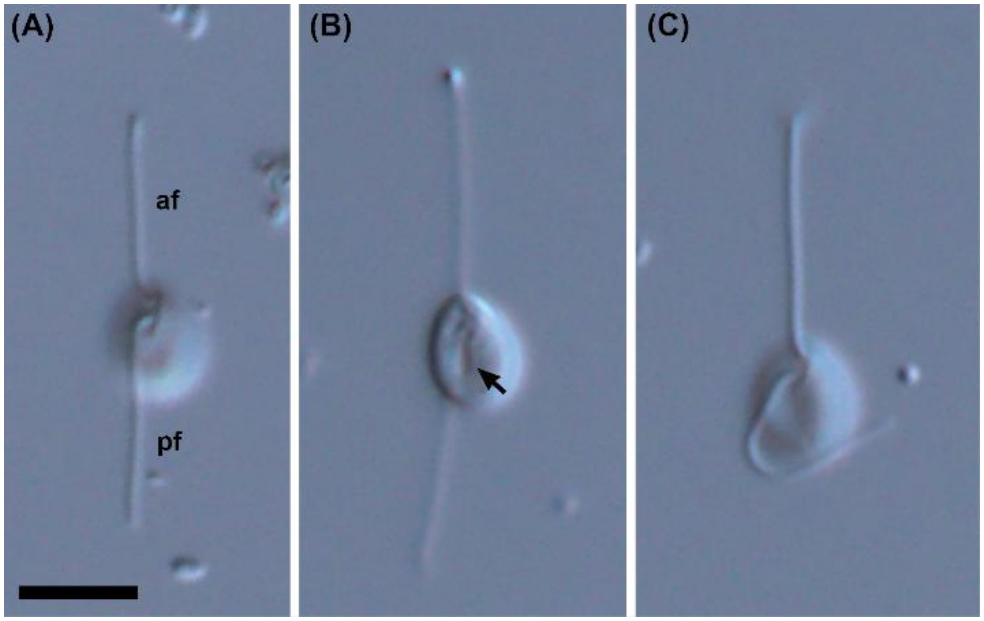
Light micrographs of *Glissandra* sp. TS056. (A) A gliding cell showing the flagellar base. (B) A gliding cell showing the ventral aperture. (C) A gliding cell changing direction. af, anterior flagellum; pf, posterior flagellum. An arrow indicates the ventral aperture. Scale bar = 5 μm.

However, strain TS056 can be distinguished from *G. innuerende* by the arrangement of the flagellar insertion sites. In strain TS056, the two flagella were inserted one behind the other along the longitudinal axis of the cell (Figures 1A & B), as in *G. oviformis*, whereas those of *G. innuerende* are inserted side by side (Patterson and Simpson 1996; Yazaki et al. 2025). Strain TS056 also differs from *G. oviformis* in the morphology of the ventral aperture. The aperture of *G. oviformis* is oval and surrounded by a distinct rim, whereas that of strain TS056 lacks a distinct rim and appears as a longitudinal groove (Figure 1B). *Glissandra similis* also possesses a ventral groove rather than a distinct aperture. However, it differs from strain TS056 in attaching to the substrate by the tip of the posterior flagellum (Lee 2006). Based on these morphological comparisons, strain TS056 can be distinguished from the described species of *Glissandra*. We performed a nucSSU rDNA phylogenetic analysis to confirm our light microscopy-based description of strain TS056. In the resultant phylogeny, strain TS056 grouped with *G. oviformis* with support values of 97.2%, 100%, and 78% from SH-aLRT, UFBoot2, and nonparametric bootstrap analysis, respectively (Figure 2). The *Glissandra* clade as a whole showed no strong affinity to any other eukaryotes, including other CRuMs members (Figure 2). The nucSSU rDNA phylogeny, together with the morphological similarity to *Glissandra* spp. Discussed above, suggests that strain TS056 is a novel species belonging to the genus *Glissandra*. We henceforth refer to strain TS056 as *Glissandra* sp. TS056 in this study.

**Figure 2.**
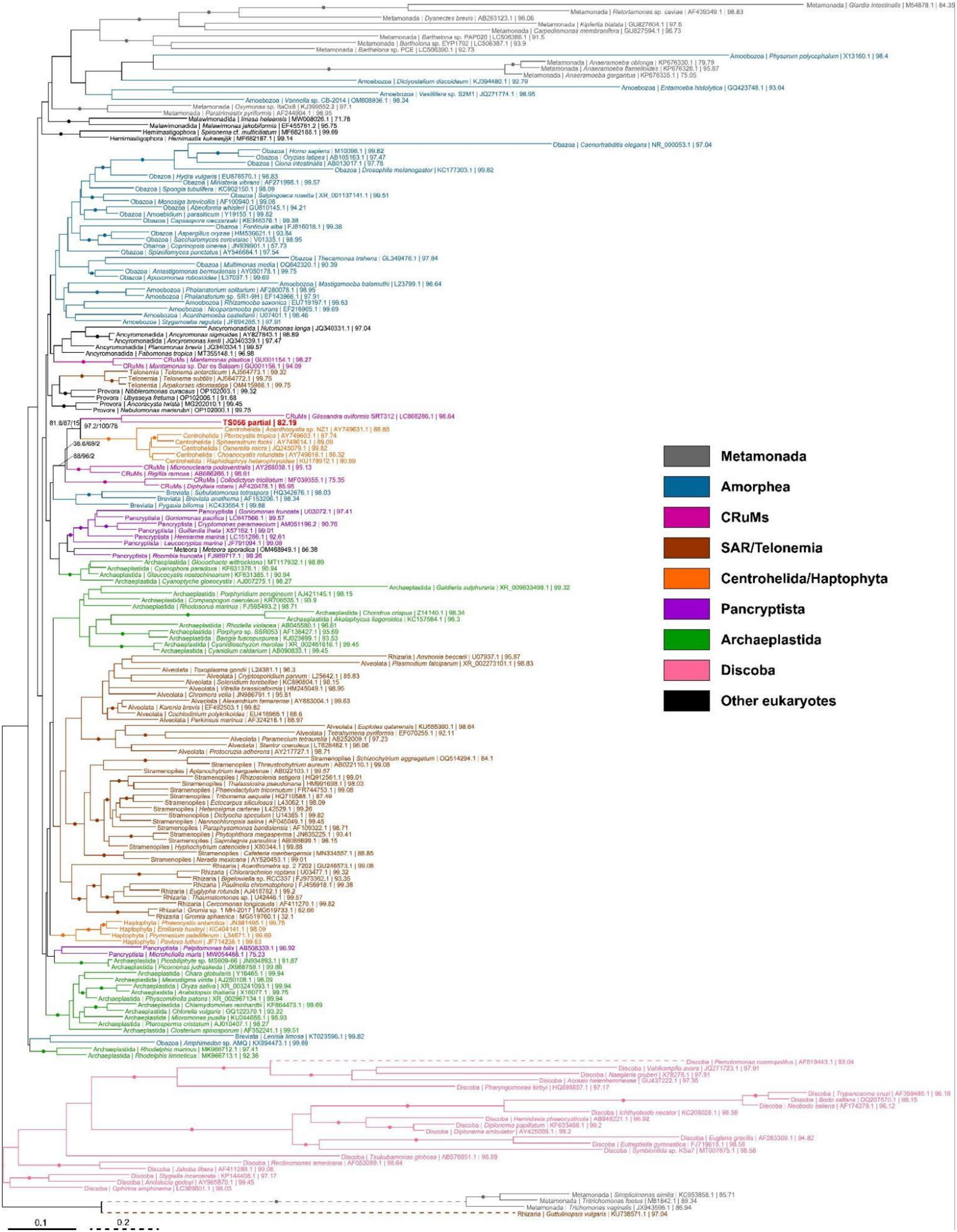
Nuclear SSU rDNA phylogeny. Tips and branches are color-coded by supergroups, according to the color reference in the figure. For each sequence, the supergroup name, species name, NCBI accession number, and percentage of coverage in the alignment are provided. Bipartitions marked by dots received SH-aLRT ≧80%, UFBoot ≧95%, and nonparametric MLBP ≧80%.

### Overview of the mitochondrial genome of *Glissandra* sp. TS056

We reconstructed the circular mt genome of *Glissandra* sp. TS056 (Figure 3). In terms of genome size and A+T content (AT%), the reconstructed mt genome of *Glissandra* sp. is compatible with the previously reported mt genomes of two members of CRuMs (Table 1). The *Glissandra* sp. mt genome is 54,818 bp with an AT% of 67.47%, the *D. rotans* mt genome is 62,563 bp with an AT% of 65.60%, and the *M. sphyraenae* mt genome is 53,051 bp with an AT% of 73.45% (Kamikawa et al. 2016; Moreira et al. 2024). The inverted repeats in the *Glissandra* mt genome, each 5,132 bp in size, are a unique feature not found in either *D. rotans* or *M. sphyraenae* mt genomes (shown as transparent arrows in Fig. 3). We found 38 palindromic repeats, each of which comprises a unique nucleotide sequence with 17-28 nt in length (see Appendix 2). Of the 38 non-conserved palindromic repeats, 24 were located in intergenic regions. The *Glissandra* mt genome has fewer palindromic sequence elements than the *D. rotans* mt genome, which harbors 83 elements, or the *M. sphyraenae* mt genome, which harbors 104 elements (Table 1).

**Figure 3.**
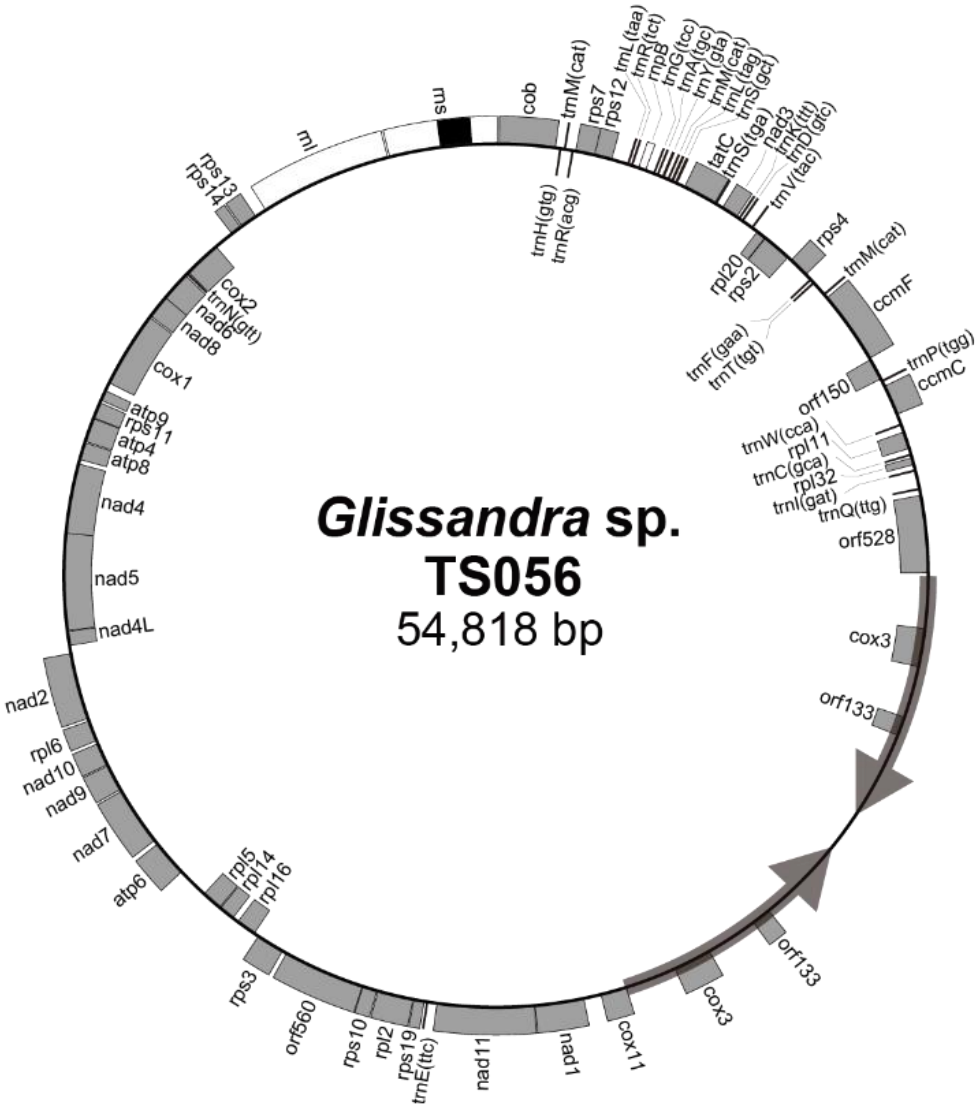
Mitochondrial genome map of *Glissandra* sp. TS056. This drawing shows the structure of the mt genome. In the circle, open boxes represent rRNA genes and the gene encoding the RNA component of ribonuclease P (*rnpB*), while grey boxes represent open reading frames. The gene encoding small subunit rRNA (*rns*) contains an intron shown in a closed box. Genes for tRNAs are shown as lines. The arrows represent inverted repeat regions.

The mt genome of *Glissandra* sp. TS056 contains 72 genes encoding 42 proteins with assigned functions, four functionally unassigned proteins, 23 transfer RNAs (tRNAs), two rRNAs, and the RNA component of ribonuclease P (Table 1; see also Appendix 3). The repertoire of genes encoding functionally assigned proteins in the *Glissandra* TS056 mt genome appeared to be a subset of that of the *D. rotans* mt genome (Figure 4A). Based on anticodon composition, the 23 tRNAs likely covered the sense codons of the standard genetic code (see Appendix 3). A single intron was found in *rns* gene encoding SSU rRNA (Figure 3). We could not confidently predict the intron secondary structure. The coding regions, including the intron in *rns*, occupy 73.7% of the *Glissandra* sp. TS056 mt genome (Table 1). The corresponding values for the *D. rotans* and *M. sphyraenae* mt genomes are 65.9% and 90.3%, respectively (Kamikawa et al. 2016; Moreira et al. 2024), indicating that the genes are more sparsely distributed in the *Glissandra* and *D. rotans* mt genomes than in the *M. sphyraenae* mt genome.

**Figure 4.**
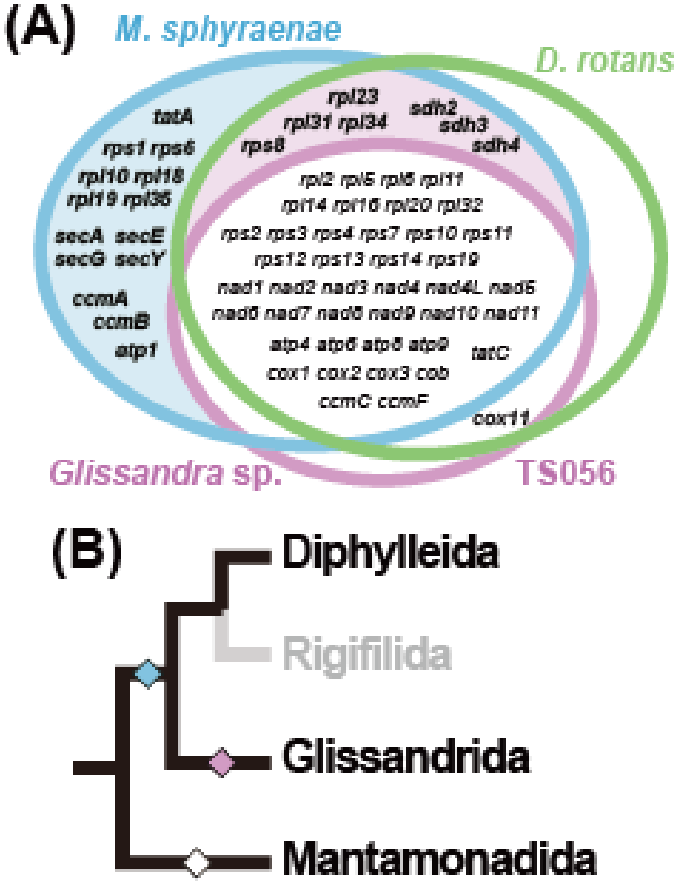
Evolution of functionally assigned mt proteins in CRuMs. (A) Venn diagram of functionally assigned mt proteins in *Mantamonas sphyrasenae, Diphylleia rotans*, and *Glissandra* sp. TS056. (B) Proposed scheme for the reduction of mt proteins during the divergence of the currently known members of CRuMs. The relationship among Diphylleida, Righifilida, Glissandrida, and Mantamonadida is based on a phylogenomic analysis of 340 nuclear proteins conducted by Yazaki et al. (2025). As no mt genome is available for *Rigifila ramosa*, we grey out the branch leading to Rigifilida. Diamonds indicate gene loss events. Blue and pink diamonds correspond to the sets of mt proteins shaded in light blue and pink in (A), respectively. An open diamond represents *cox11* loss in a mt genome on the branch leading to Mantamonadida.

## Discussion

### Reduction of the repertoire of functionally assigned proteins in CRuMs mt genome evolution

Among the completed CRuMs mt genomes currently available, the *Glissandra* sp. TS056 mt genome appeared to possess a less rich repertoire of mt genome-encoded, functionally assigned proteins than that of *D. rotans* or *M. sphyraenae* (Figure 2A). If we assume no lateral gene acquisition in mt genome evolution in CRuMs, the mt genome of the ancestral member of CRuMs likely encoded at least a set of functionally assigned proteins found in the three mt genomes determined completely so far (Figure 4A). A nuclear phylogenomic analysis suggested that Mantamonadida and then Glissandrida diverged from the main trunk of the CRuMs tree in this order, followed by the separation of Rigifilida and Diphylleida (Yazaki et al. 2025; Figure 4B). Thus, we propose that the protein set uniquely found in the *M. sphyraenae* mt genome, corresponding to the protein shaded in light blue in the Venn diagram in Figure 4A, was lost in the common ancestor of Glissandrida, Rigifilida, and Diphylleida (marked by a blue diamond; Figure 4B). Mantamonads should have lost *cox11*, as this gene was found in both *D. rotans* and *Glissandra* sp. TS056 mt genomes (marked by an open diamond; Figure 4B). We propose that the genes encoding four ribosomal proteins and three subunits of succinate dehydrogenases were lost from the mt genome on the branch leading to Glissandrida (marked by a pink diamond; Figure 4B).

Despite the reductive tendency in gene repertoire, the mt genome size of *Glissandra* sp. TS056, which harbors 46 open reading frames, is comparable to that of *M. sphyraenae*, which has 63 ORFs (Table 1). There are two reasons to explain this contradiction: First, genes are more sparsely distributed in the *Glissandra* sp. TS056 mt genome than in the *M. sphyraenae* mt genome (Table 1). Notably, a similar sparse gene distribution was reported in the *D. rotans* mt genome (Table 1), although its intergenic region appeared rich in short palindromic repeats (Kamikawa et al. 2016). Short palindromic sequence elements were found in the *Glissandra* sp. TS056 mt genome, but their nucleotide sequences are not conserved (see Appendix 2), implying that the two CRuMs mt genomes established the currently observed palindromic sequence elements by unknown but evolutionarily distinguishable processes. Second, the *Glissandra* sp. TS056 mt genome bears inverted repeats (IRs) spanning >10 Kbp in total (Fig. 3). Moreover, each IR contains only *cox3* and *orf133* (Fig. 3). Gene sparseness and presence/absence of short palindromic sequence elements may be points to note in future studies reporting mt genomes of new CRuMs members, particularly those related more closely to Glissandrida, Rigifilida, and Diphylleida than Mantamonadida in the organismal tree.

### Unresolved issues in the mt genome evolution in CRuMs left for future researches

By determining the complete mt genome of *Glissandra* sp. TS056, we updated the understanding of mt genome diversity in CRuMs. Compared to the *D. rotans* and *M. sphyraenae* mt genomes, which appeared fairly rich in functionally assigned proteins, the current mt genome of *Glissandra* sp. TS056 appears to have been shaped by a reductive process. Sequencing the mt genome of *R. ramosa* or those of other members of Rigifilida, currently the sole known CRuM group of which mt genomes remain uncharacterized, is an apparent next step toward deciphering more detailed mt genome evolution in this eukaryotic assemblage. In addition, we doubt whether Mantamonadida, Rigifilida, Diphylleida, and Glissandrida sufficiently represent the diversity of this taxonomic assemblage, which was essentially achieved only by Brown et al. (2018) and Yazaki et al. 2025. Many members of the CRuMs clade may remain unstudied in natural environments, and their mt genomes may hold clues to understanding mt genome evolution in CRuMs and eukaryotes as a whole.

## Acknowledgements

This work was supported by grants from the Japan Society for the Promotion of Science (23K27226 awarded to Y. I., 24K09587 to T. N., and 26K09430 to T.S.). R. I. is supported by JST SPRING Grant Number JPMJSP2124.

## Data availability

The raw DNA-seq and RNA-seq data are available from the Sequence Read Archive under accession DRR1300845 and DRR1300846. The filtered sequence reads, phylogenetic data, and the GenBank file of the mt genome are available upon request to the corresponding author.

---

**Appendix 1.**
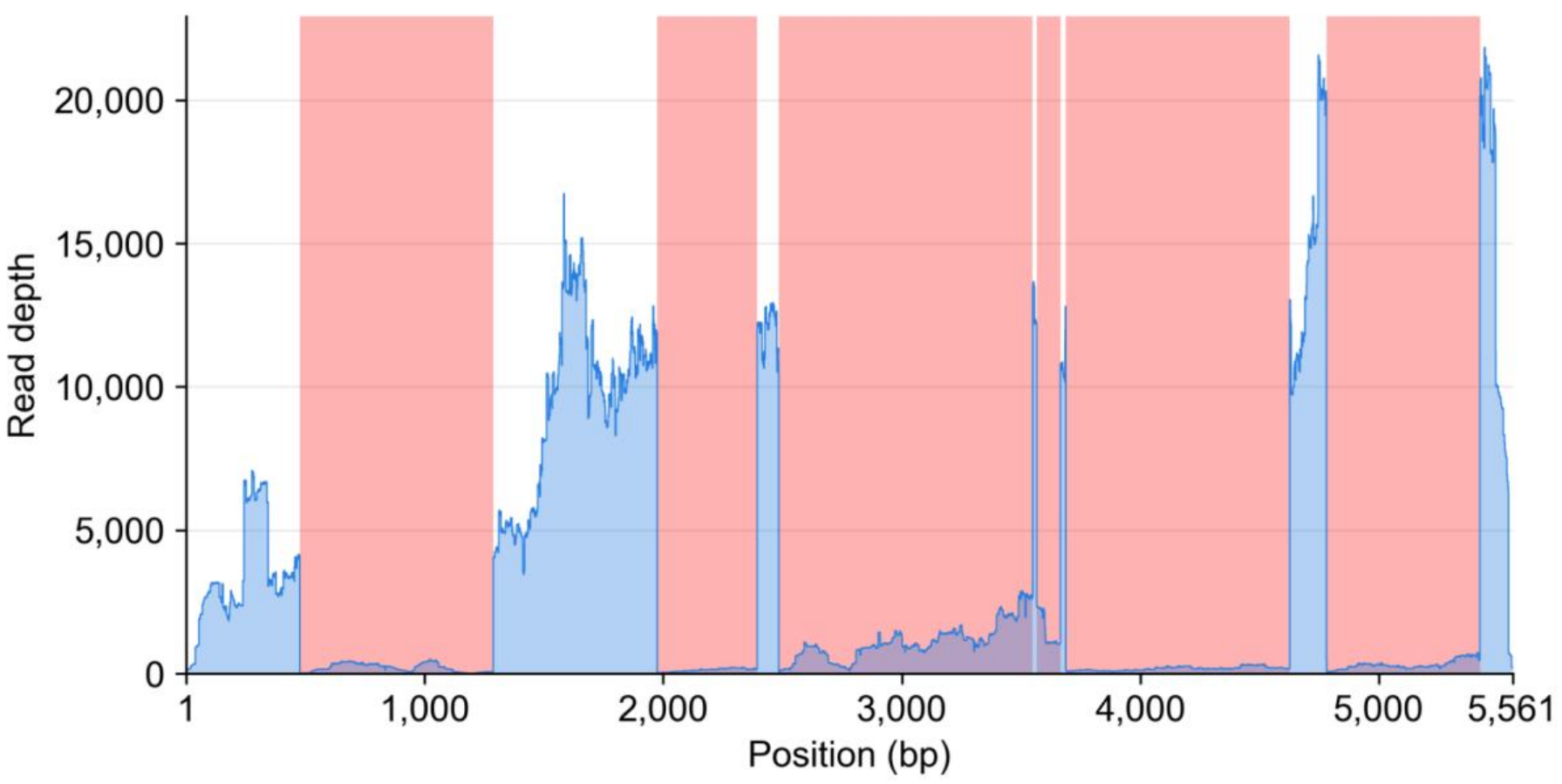
Predicted intron regions in the TS056 genome contig encoding an SSU rRNA. RNA-seq reads were mapped to the nuclear genome contig encoding an SSU rRNA. The vertical axis indicates the depth of RNA-seq reads mapped to the particular genome contig. The areas shaded in pink correspond to the putative introns.

**Appendix 2.**
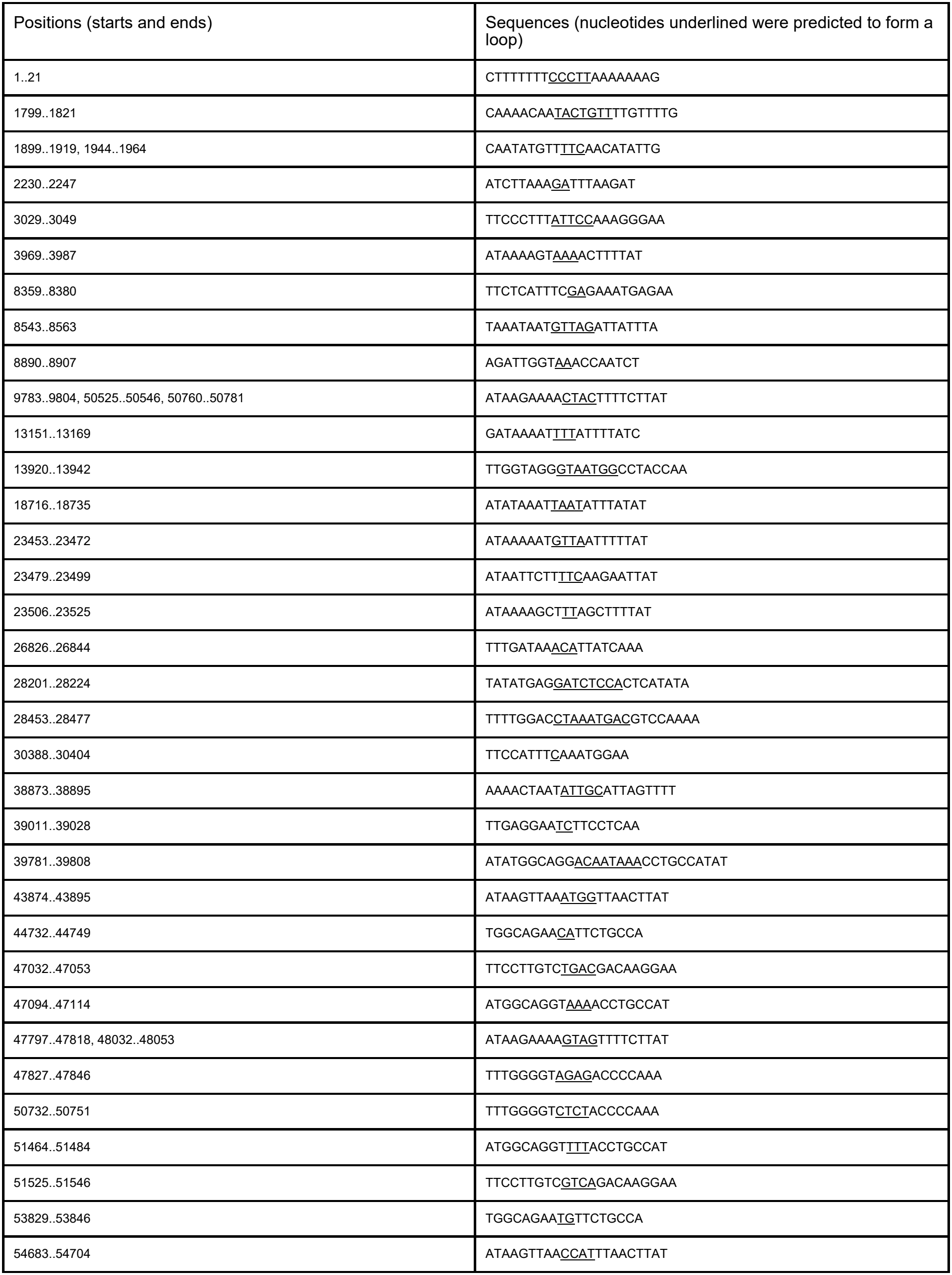
Palindromic sequence elements in the mt genome of *Glissandra* sp. TS056.

**Appendix 3.** Repertoire of tRNA anticodons in the mt genome of *Glissandra* sp. TS056.

| codon |  | anticodon | codon |  | anticodon | codon |  | anticodon | codon |  | anticodon |
|---|---|---|---|---|---|---|---|---|---|---|---|
| UUU | Phe/F | GAA | UCU | Ser/S | UGA | UAU | Tyr/Y | GUA | UGU | Cys/C | GCA |
| UUC |  |  | UCC |  |  | UAC |  |  | UGC |  |  |
| UUA | Leu/L | UAA | UCA |  |  | UAA | term | - | UGA | term | - |
| UUG |  |  | UCG |  |  | UAG |  |  | UGG | Trp/W | CCA |
| CUU | Leu/L | UAG | CCU | Pro/P | UGG | CAU | His/H | GUG | CGU | Arg/R | ACG |
| CUC |  |  | CCC |  |  | CAC |  |  | CGC |  |  |
| CUA |  |  | CCA |  |  | CAA | Gln/Q | UUG | CGA |  |  |
| CUG |  |  | CCG |  |  | CAG |  |  | CGG |  |  |
| AUU | Ile/I | GAU | ACU | Thr/T | UGU | AAU | Asn/N | GUU | AGU | Ser/S | GCU |
| AUC |  |  | ACC |  |  | AAC |  |  | AGC |  |  |
| AUA |  |  | ACA |  |  | AAA | Lys/K | UUU | AGA | Arg/R | UCU |
| AUG | Met/M | CAU | ACG |  |  | AAG |  |  | AGG |  |  |
| GUU | Val/V | UAC | GCU | Ala/A | UGC | GAU | Asp/D | GUC | GGU | Gly/G | UCC |
| GUC |  |  | GCC |  |  | GAC |  |  | GGC |  |  |
| GUA |  |  | GCA |  |  | GAA | Glu/E | UUC | GGA |  |  |
| GUG |  |  | GCG |  |  | GAG |  |  | GGG |  |  |

